# A Robotic Approach to Assist Mediolateral Walking Stability in Humans: Evidence from Narrow Beam Walking

**DOI:** 10.64898/2026.12.04.755746

**Authors:** Amirreza Naseri, Varun Nalam, Joshua R. Tacca, He (Helen) Huang

**Affiliations:** Department of Biomedical Engineering, University of North Carolina at Chapel Hill and North Carolina State University, Raleigh, NC 27695 USA

**Keywords:** balance, exoskeleton, mediolateral stability, wearable robotics, narrow-beam walking

## Abstract

**Objective:** Balance is a fundamental requirement for stable bipedal locomotion, requiring multiple complex strategies working together. While most lower limb exoskeletons have been designed to assist locomotor functions in the sagittal plane, limited studies have addressed the control requirements to stabilize walking balance which requires active control in the frontal plane. This study aims to develop and evaluate a mediolaterally powered hip exoskeleton that enhances frontal-plane walking balance.

**Methods:** Building on inverted-pendulum models of bipedal walking, we designed a controller that regulates frontal-plane whole-body angular momentum about the stance foot (WBAM_foot_). The controller applies assistive torques at the bilateral hip abduction/adduction joints to counteract destabilizing body momentum while preserving the user’s natural balance responses. Able-bodied participants performed narrow-beam walking, a task that inherently challenges mediolateral stability, with and without exoskeleton assistance.

**Results:** Participants walked an average of 9.4% longer on the beam with assistance than without it. Assistance also reduced mediolateral center-of-mass displacement and WBAM_foot_ deviation.

**Conclusion:** Regulating frontal-plane WBAM_foot_ through hip abduction/adduction assistance effectively improves mediolateral walking balance as shown by distance traversed on a narrow beam.

**Significance:** This work establishes a new direction for wearable robots that assist balance control, with potential application to individuals with sensorimotor deficits.

## I. Introduction

Bipedalism and its adaptability is a hallmark of humans [1]. Since bipedal walking is inherently unstable, the capability of humans to control the center of mass (CoM) relative to the base of support without falls [2] (i.e., balance control) is foundational to bipedalism. This balance control capability is mainly addressed actively in the mediolateral direction [3], [4]. The human base of support is inherently limited in the frontal plane during single-limb stance. Since the single-support base of support is confined to the area of one foot, any unchecked lateral displacement of the CoM beyond the stance foot creates a destabilizing gravitational moment about that foot that, if not arrested, leads to a loss of balance. Constraining this excursion at each single stance phase is therefore a fundamental, recurring objective of balance control throughout the gait cycle [5]. To stabilize the CoM within the constrained mediolateral base of support, humans utilize a combination of actively regulating lateral foot placement based on CoM position and velocity [2], [4] and whole-body angular momentum (WBAM) by coordinating torso and lower limb motion [6]. Under these cases, regulating WBAM becomes the key mechanism for maintaining mediolateral balance [7].

Augmenting human locomotion using exoskeletons was once an ambitious research goal, but it is now becoming a practical and impactful reality. Powered lower limb exoskeletons have been successfully developed to act in the sagittal plane to assist with stepping, enhance forward propulsion, or improve energetic efficiency in walking [8]. Notable achievements include the use of ankle exoskeleton assistance during push-off to reduce the metabolic cost of humans during walking by 7–23 % [9]–[12]. Energetic benefits have also been shown when walking while carrying a load or on uneven terrains through coordinated hip, knee, or ankle assistance from exoskeletons [13], [14]. A soft exosuit that assists with hip extension improved paretic limb propulsion and walking speed in stroke survivors [15]. However, these exoskeletons, acting in the sagittal plane, do not address many of the challenges related to walking stability and balance [16]. Human users must rely entirely on their own intrinsic neuromuscular control for maintaining mediolateral or side-to-side balance [4]. Users with movement deficits often rely on crutches and walkers to ensure upright balance when walking with exoskeleton assistance [8]. This reliance on external support underscores the need to actively address mediolateral walking stability in exoskeleton design [8].

Using exoskeletons to achieve robustness in walking stability has become an emerging frontier in exoskeleton research in recent years. Although limited researchers have begun to explore various ankle and hip exoskeleton designs and control to address walking stability in humans [16]–[19]. Among them, one prevalent approach is to develop hip exoskeletons which are used to power hip abduction and adduction, to improve mediolateral walking stability, given that lateral hip torques can influence the CoM motion side to side. Two control concepts are explored to facilitate the above approach. The first concept is to design perturbation-triggered hip exoskeleton control for stability restoration. One research group implemented a phase-specific on-off controller that applied a constant bilateral hip abduction/adduction torque during single-leg stance after platform perturbations on the foot [20]. This open-loop control strategy led to systematic changes in lateral foot placement following sudden disturbances. However, this study did not directly quantify balance metrics and their improvements with exoskeleton assistance, compared to the no hip assistance condition. Other studies have designed closed-loop exoskeleton controllers to maintain the extrapolated center of mass (XCoM) within the base of support when external perturbations caused the XCoM to exceed its bounds [21], [22]. However, these studies only demonstrated the feasibility of XCoM manipulation on a single able-bodied subject, without systematically quantifying improvements in walking stability following perturbations.

The second strategy is to proactively modulate gait parameters, such as step width, during every stride to enhance bipedal stability even in the absence of discrete perturbations. For example, in prior research, Alili et al. designed closed-loop control to modulate virtual hip stiffness during treadmill walking [23], [24]. Another group demonstrated that even small torques (10–20 N.m) applied to hip abduction/adduction can shape lateral step width [25]. Park et al. showed that modest frontal-plane hip torques timed with the biological abductor moment could reduce metabolic cost and increase step width [19]. While these approaches have been demonstrated to influence certain metrics related to balance, these changes have not been shown to translate into observable improvements in user balance, particularly during tasks when demands for mediolateral balance control are intensified.

The limitations of these existing strategies highlight a critical gap in assistive robotics: how to provide assistance that is both reactive to continuous instabilities and aligned with human balancing strategies. While perturbation-triggered exoskeleton control may react timely, it is unclear whether the control goal of exoskeletons is aligned with the human’s natural perturbation response for balance control assistance. More importantly, this control concept is inherently reactive to external perturbations and cannot address the continuous walking instabilities arising from intrinsic human balance control deficiencies or complex terrain conditions. Conversely, proactive exoskeleton control can continuously modulate balance metrics, such as by influencing step width, but increasing or decreasing step width using a hip exoskeleton does not necessarily mean improved walking stability. The “desired” step width depends on the studied population and the complexity of the walking environment. Since this is an open question, rather than modulating an indirect proxy for stability, we directly address the instability that humans face during normal locomotion.

To address these limitations, this paper presents a continuous, reactive momentum-based controller for a mediolateral powered hip exoskeleton designed to assist natural torso-balancing strategies during challenging locomotion. There are three primary contributions of this: First, we establish a control framework grounded in an inverted-pendulum three-link dynamic model that analytically derives corrective hip torques to minimize whole-body angular momentum (*WBAM*_foot_) and drive mediolateral center-of-mass (CoM) displacement and velocity toward zero. Second, we implement a real-time sensing and actuation scheme using three wearable inertial measurement units (IMUs) that applies coordinated bilateral hip torques only when torso sway exceeds a 5^*°*^ threshold, maintaining controller transparency during unperturbed gait to preserve user autonomy. Third, we experimentally validate the framework on ten able-bodied human participants during narrow-beam walking, demonstrating that active hip mediolateral torque assistance significantly reduces CoM sway deviations and improves dynamic balance performance.

To our knowledge, this work provides the first direct evidence that assisting mediolateral hip mechanics can facilitate human balance control. The presented exoskeleton control is grounded in the biomechanical study of human balance control during walking. We believe that our work points to a general strategy for human–machine interactions, where robots provide supportive balance intervention while preserving the user’s autonomy. In addition, our study extends existing balance control frameworks of wearable exoskeleton design by demonstrating the feasibility of assisting human balance through mediolateral hip torque regulation. By validating a momentum-based control strategy, this work supports the ongoing development of assistive technologies that may, with further research and refinement, provide new pathways for training or assisting balance control in populations with neuromotor deficits.

## II. Methods

### A. Momentum-Based Control Architecture

To formulate the balance assistance, we distinguish between the physical representation of the human-exoskeleton system and the desired control target. We utilize the Inverted Pendulum (IP) model as a control template to define the desired stability characteristics, aiming to keep the center of mass (CoM) above the base of support. Conversely, to capture the actual dynamics of the user, we represent the human-exoskeleton system as a three-link articulated chain in the frontal plane, comprising the torso (T) and two lower limbs (L, R).

The assistance is designed to minimize the error between these actual three-link dynamics and the idealized IP dynamics. By regulating the actual *WBAM*_*foot*_ to follow the IP reference, the exoskeleton dampen the excessive momentum that stabilizes the torso relative to the base of support. To implement this architecture, we first define the system configuration vector based on this three-link geometry:

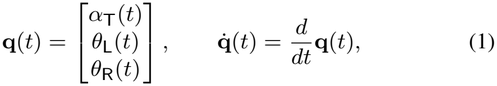

where *α*_T_ is the torso sway angle and *θ*_*{*L,R*}*_ are the leg ab/adduction angles relative to the vertical (positive values denote abduction).

For our evaluation of whole body angular momentum about the stance foot represented in the following equations as *WBAM*_*foot*_, we obtained the mass, rotational inertia, and position of the center of mass of each segment of the human body from [26] and scaled to each participant using their height, weight, and leg length (measured from greater trochanter to the ground). The whole body angular momentum about the stance foot contact (S) is

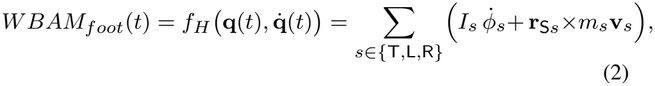

with

1. *I*_*s*_ and *m*_*s*_: planar moment of inertia and mass of segment *s* [26];
2. 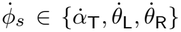: the segment’s angular rate, taken directly from 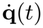;
3. 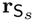: vector from S to the segment center of mass;
4. 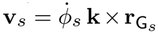, so that 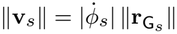via the rigid-body relation in planar motion. 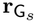 is a segments’ CoM offset from the hip joint [26].

For any instant, a momentum–balanced posture satisfies *WBAM*_*foot*_ = 0. To define the control target, we represent the system’s balance state using the deviation of the whole-body CoM from the beam’s center line.

The horizontal CoM displacement (ΔCoM) is calculated as the mass-weighted sum of the lateral projections of each segment. By utilizing global angles (*α*_T_, *θ*_L_, *θ*_R_) measured relative to the vertical, the total horizontal shift from the neutral standing position is given by:

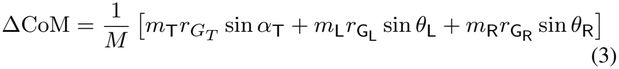

where *M* is the total system mass. In this formulation, 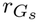represents the local distance from the respective joint to each segment’s center of mass: the stance foot for the stance leg, and the hip joint for the torso and swing leg. Because the IMUs were zeroed during a neutral standing posture, this sum approximates the net lateral mass-redistribution. This ‘template’ model allows the controller to react to the aggregate sway of the system without the computational overhead of a full recursive kinematic chain, which is essential for the high-frequency real-time response required on the narrow beam. The whole-body CoM velocity 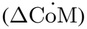 is subsequently determined by taking the time derivative of the CoM position as defined in Eq. 4:

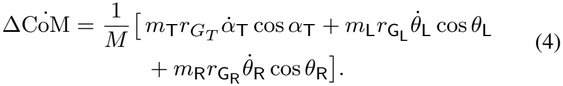

The relationship between CoM and *WBAM*_*foot*_ is dictated by the specific constraints of the beam-walking task. While the 4 cm width of the beam provides a finite physical base of support, it is functionally restrictive relative to the magnitude of natural whole-body sway. On such a narrow surface, the user’s ability to modulate the Center of Pressure (CoP) is severely limited, rendering it insufficient to counteract gravitational tipping moments. Consequently, any significant lateral displacement of the CoM (ΔCoM) from the vertical line passing through the beam center creates a gravitational torque that causes a corresponding change in whole-body angular momentum 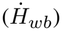. To maintain a dynamic balance where *H*_*wb*_ *≈* 0 without falling, the system must prioritize returning the CoM to a position directly above the thin base of support. By setting the target CoM position and velocity to zero in Eq. 5, we derive the torso configuration (*α*_*T,d*_, 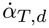) required to satisfy the momentum-balance condition under these constrained environmental conditions.

**Fig 1.**
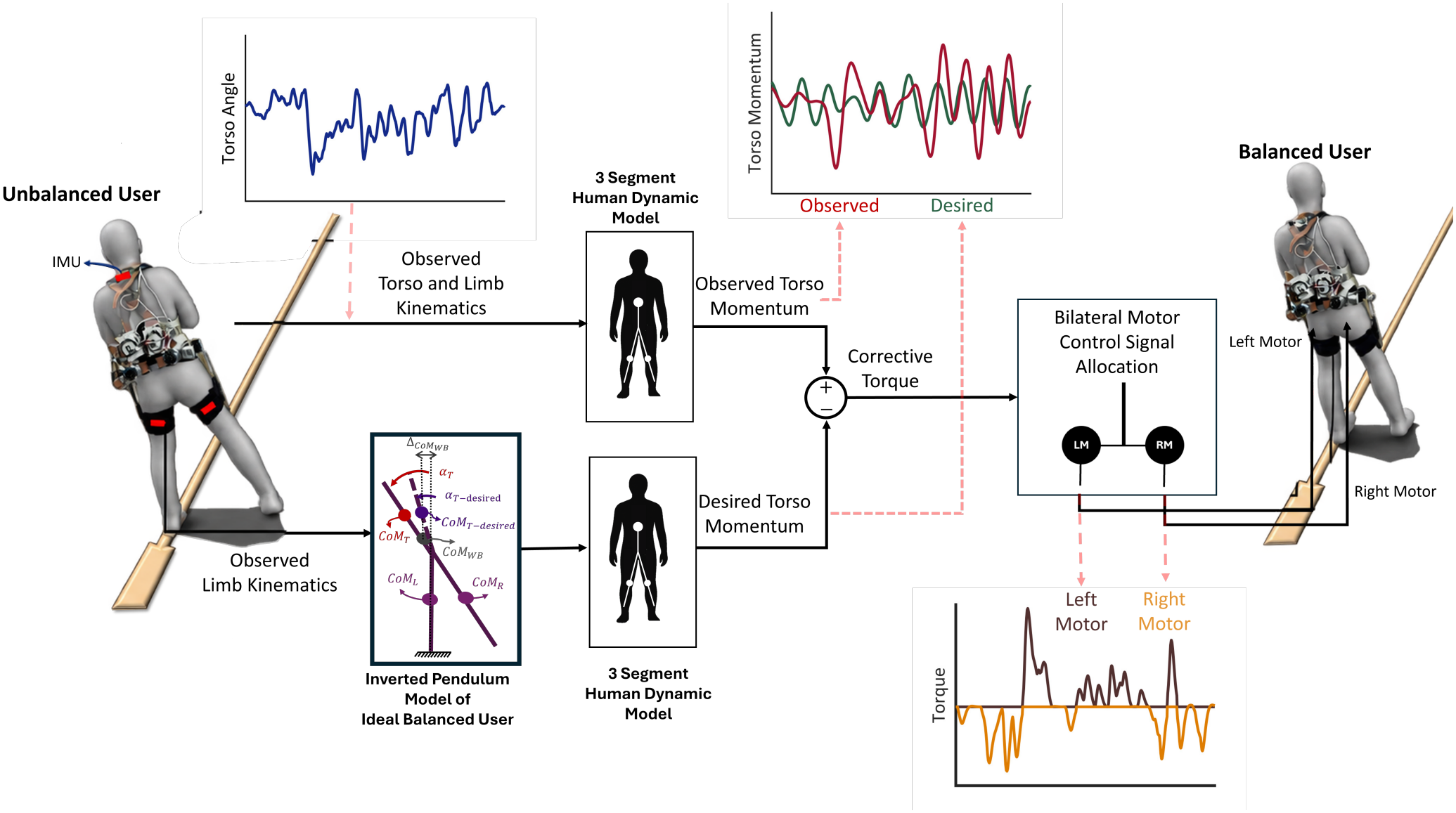
Overview of the momentum-based control mechanism for mediolateral balance using a hip exoskeleton during narrow beam walking. The participant wears a hip exoskeleton equipped with IMUs on the torso and legs to capture frontal-plane joint angles and velocities: torso sway angle/velocity 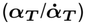 and leg ab/adduction angles/velocities. These angles are input into two models: (i) an inverted pendulum model to estimate the desired torso angle and angular velocity that would drive the net whole body CoM displacement and CoM velocity to zero, thereby canceling leg-induced whole-body angular momentum, and (ii) a three-segment human dynamic model to compute the actual and desired torso momentum. The controller compares the desired and measured torso momentum to compute excess momentum and derives a corresponding corrective torque. This torque is scaled and distributed between the right and left motors (stance and swing legs). The resulting hip torques reduce outward sway and stabilize the body posture, enabling more sustained beam walking. To comply with bioRxiv policies, we anonymized the participant in the photo using generative artificial intelligence.

To achieve the idealized stability of the IP model (zero net *WBAM*_*foot*_), both ΔCoM and 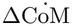 must be zero. Solving these conditions for The torso states yield the desired torso sway angle and velocity:

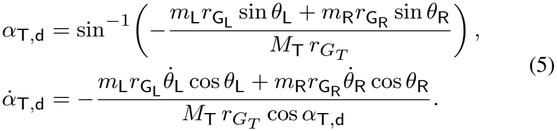

Evaluating (2) at these reference values yields the desired whole-body momentum *H*_wb,d_(*t*) = 0. The controller, therefore, monitors the torso contribution and injects hip torque to keep it as close as possible to its desired value.

The torso angular momentum about the stance foot is

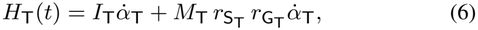

where 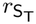is the instantaneous moment arm from the torso CoM to the stance foot. In the three–link geometry, it is

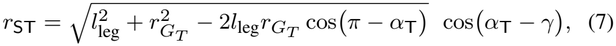

with *γ* an auxiliary angle defined by the triangle formed by the stance leg and torso segment and *l*_leg_ is the leg length.

A desired torso momentum *H*_T,d_(*t*) is obtained by substituting the reference angles 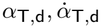from (5) into (6)–(7).

The momentum-error state is therefore

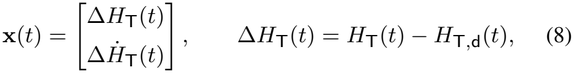

so that **x**(*t*) = **0** implies the torso alone perfectly cancels leg-caused momentum.

The controller delivers a bilateral hip-adduction torque that drives **x**(*t*) *→* **0** while leaving primary balance authority with the user. The raw torque vector is

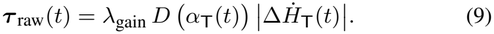

in which the distribution matrix (D) is:

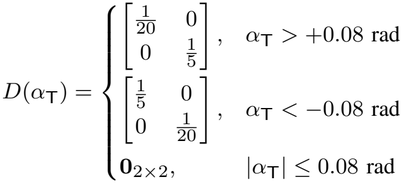

and the scalar gain was considered to personalize the assistance, and it is restricted to *λ*_gain_ *∈* [0.75, 1]. The controller scales (using *D*(*α*_T_)) the corrective torque asymmetrically across limbs. Specifically, 20 % of the computed torque is applied to the hip joint of the stance leg, while 5 % is applied to the swing leg (Fig. S2). The stance leg is determined based on torso sway angle: if the sway exceeds +0.08 radians, the right leg is treated as the stance; if less than –0.08 radians, the left leg is the stance. A dead zone of ±0.08 radians is enforced to avoid overcorrection for natural sway.

We take the absolute value of the derivative 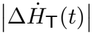 to ensure a unidirectional torque output that always acts to adduct the hip joint and draw the torso and leg back toward the midline. This design choice suppresses oscillatory behavior that may otherwise arise if the controller switched torque polarity across small sway deviations. Rather than compensating bidirectionally, the system provides a consistent restoring influence that helps the user resist outward sway, a behavior aligned with natural balance strategies such as “catching” the torso via stance-side hip torque.

Importantly, the “low-torque” nature of the assistance (applying only a small percentage of the full corrective torque by *λ*_gain_ *D*(*α*_T_(*t*))) ensures that the user remains in control and can exploit their own neuromuscular responses while benefiting from subtle corrections. This philosophy is motivated both by pilot experiments and aligns with prior findings suggesting that partial torque assistance (e.g., 15–20%) is often sufficient to improve stability and reduce effort without disrupting voluntary control [14], [27].

After determining *τ*_raw_(*t*), the raw command is filtered by a 2nd-order Butterworth filter:

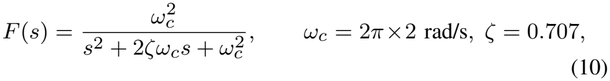

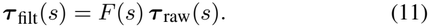

In the control strategy for the hip exoskeleton, the calculated torque *τ*_filt_ based on momentum compensation is applied using an admittance controller. Each actuator at the hip runs a velocity-mode admittance:

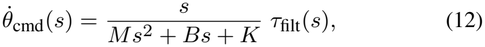

with *{M, B, K}* = *{*1*×*10^*−*3^, 1*×*10^*−*2^, 5*×*10^*−*2^*}*. The motion control drives track 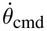 at 4 kHz, giving the smooth torque assistance felt by the user. The admittance controller is designed to manage the interaction between the user and the exoskeleton, simulating a second-order mechanical system with adjustable stiffness *K*, damping *B*, and inertia *M*. Although admittance control is typically used to shape mechanical impedance through commanded joint motion, in our case, we set the virtual stiffness *K*, damping *B*, and inertia *M* to very low values, effectively minimizing any velocity or position tracking and allowing the controller to behave as a torque source.

This controller is implemented in a two-level hierarchical control architecture. The high-level admittance controller computes the desired joint velocities based on the interaction torques and the specified mechanical impedance parameters. These velocities are then fed to the low-level PID velocity controllers, which drive the individual BLDC motors of the exoskeleton [28]. The use of an admittance controller ensures the overall system remains passivity-based, promoting safe and stable human-robot interaction. By implementing virtual damping and stiffness, even at low values, the controller mimics a passive mechanical system, helping to prevent excess energy injection into the user and facilitating intuitive assistance during dynamic tasks [29].

The admittance control system is implemented using a TwinCAT (Beckhoff Automation GmbH, Germany) real-time control system operating at 1 kHz [30]. This high-frequency operation allows for precise control and rapid adjustments, enabling effective human-robot interaction.

### B. Hip Exoskeleton Real-Time Control System

The hip exoskeleton used in this study is designed to provide mediolateral assistance through the application of torque at the hip joint. The complete wearable system has a total mass of approximately 6 kg. The actuators are electrically powered and driven by on-board control electronics worn by the user. The exoskeleton utilizes high-torque, high-bandwidth actuators to achieve the necessary performance for balance control. Each actuator consists of a Maxon EC-60 brushless motor coupled with a 100:1 harmonic gear drive (CSD-20-100-2A-GR-SP674, Harmonic Drive, MA, USA). This setup allows the exoskeleton to deliver the required torques while maintaining a compact and lightweight design [28].

The actuators are mounted on the back of the exoskeleton, with the axes of rotation aligned with the user’s hip joints in the mediolateral direction to minimize shear forces. The exoskeleton is secured to the user using an adjustable climbing harness and a Thoracic Lumbar Support Orthosis (Spinal Technology, MA), ensuring proper alignment and user comfort. Passive hinges are incorporated into the design to accommodate the flexion-extension movements of the hip without compromising the abduction-adduction control.

The control system for the exoskeleton is built on an EtherCAT-based architecture, which provides the necessary communication speed and synchronization for real-time control. The system includes a data acquisition unit utilizing KEB Automation’s C6 Router (KEB Automation KG, Barntrup, Germany) [31], which interfaces with the IMU sensors (Microstrain, 3DM-CV7-AHRS) via UART and EtherCAT. This setup enables real-time measurement of segment angles and velocities, which are essential for calculating the corresponding momenta and implementing the admittance control strategy.

The controller is developed using Simulink (The MathWorks, Natick, MA, USA) [32] and runs on the TwinCAT real-time operating system, which allows the control loops to execute at a frequency of 1 kHz. This high-frequency control is crucial for maintaining the responsiveness of the exoskeleton, especially during dynamic tasks such as balance recovery and compensatory movements.

### C. Experimental Protocol

The objective of the study was to evaluate the effectiveness of a hip exoskeleton in enhancing balance during challenging tasks, that would result in mediolateral instability. We selected narrow beam walking task because maintaining stability during balance beam walking requires modulating *WBAM*_*foot*_ with coordinated torso and lower limb motions and makes other balance strategies, such as regulating foot placement in the frontal plane, largely ineffective. By asking participants to fold their arms, we further limited alternative balance strategies, ensuring that any observed improvement could be attributed to hip assistance from the exoskeleton. Beam walking drastically reduces the base of support, acutely challenging mediolateral stability and magnifying even minor balance disturbances [7].

**Fig 2.**
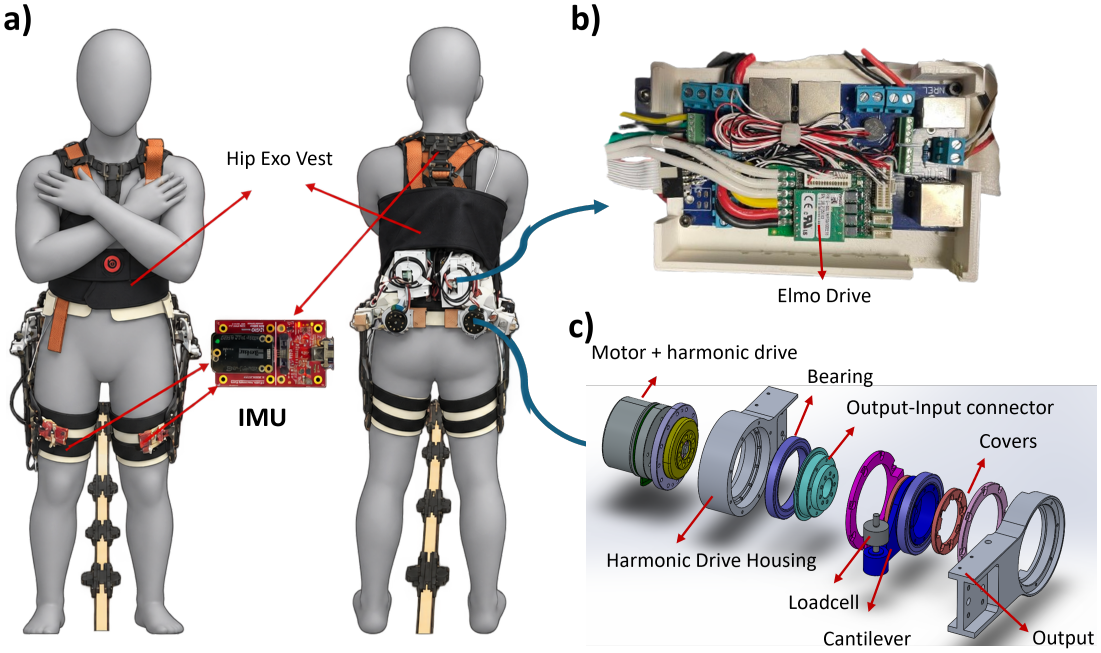
Hip exoskeleton hardware, sensing, and electronics used for momentum-based control. (a) *Experimental setup and sensor placement*. An able-bodied participant wears the hip exoskeleton secured with a thoracolumbar orthosis and harness. Two ab/adduction actuators are aligned with the anatomical hip axes. Three IMUs (torso, left leg, right leg) provide segment angles and angular velocities used to estimate whole-body angular momentum (WBAM) in real time; the narrow beam is shown for context. (b) *Control electronics enclosure*. Real-time control and power electronics packaged in a compact box: dual Elmo servo drives for the bilateral hip actuators, EtherCAT communication, power distribution, and protection circuitry. The TwinCAT-based controller runs at 1 kHz and streams velocity commands to the drives’ internal 4 kHz loops. (c) *Actuator exploded view*. Maxon EC-60 BLDC motor coupled to a 100:1 harmonic drive (CSD-20-100) with output bearing, housing, and an in-line load cell integrated via a cantilevered linkage; covers and connectors are shown for completeness. To comply with bioRxiv policies, we anonymized the participant in the photo using generative artificial intelligence.

Performance on narrow beams correlates strongly with lateral instability and can reveal subtle balance impairments undetected by level-ground walking tests [33], [34]. In a prospective, longitudinal study of walking on three narrow beams with widths of 4, 8, and 12 cm (12 m total length), a one meter increase in beam-walking distance corresponded to 32 % lower 12-month odds of falling [35], showcasing the correlation betwee beam walking performance and balance. The beam measured 5.6 meters in total length, with the first 0.6 meters having a width of 8.4 cm to allow participants to initiate the task safely. The remaining 5 meters of the beam narrowed to 4 cm in width, creating a demanding balance condition that required precise mediolateral control throughout the trial.

All participants recruited for this study were naive to the use of hip exoskeletons and had no prior experience with robotic balance assistance for the narrow beam walking task. To account for the novelty of the narrow beam walking task and the wearable device, a rigorous familiarization protocol was conducted prior to formal data collection. This included (i) no exoskeleton beam practice (unencumbered baseline) to establish a consistent balance baseline, (ii) walking with the exoskeleton in transparent mode to adapt to the device’s added mass and inertia, and (iii) trials in active assist mode to familiarize the user with the momentum-based timing of the assistive torques. This protocol ensured that the reported improvements in walking distance and stability were attributable to the exoskeleton control strategy rather than initial task learning.

#### a) Participant Details

A total of ten able-bodied participants (7 males and 3 females; ages 21–36 years; Table I) were recruited to complete the beam walking experiments with/without wearing exoskeleton. The criteria for inclusion in the study was that the participants were 18 years or older, weigh less than 280 lbs, are not pregnant, and had no known neurological or musculoskeletal impairments affecting their gait or balance or their ability to follow instructions or provide informed consent. One participant was excluded prior to conduction of trials as they were not able to comfortably don the exoskeleton, due to the height of the participant.

The study protocol was approved by the Institutional Review Board (IRB) at North Carolina State University, and written informed consent was obtained from each participant prior to data collection, in accordance with institutional ethical guidelines (North Carolina State University IRB# 26454).

**TABLE 1.** Demographic Information of the Participants.

| **ID** | **Age (yr)** | **Sex** | **Height (cm)** | **Weight (kg)** | **Leg Length (cm)** |
|---|---|---|---|---|---|
| AB01 | 30 | Male | 172 | 90.71 | 93 |
| AB02 | 29 | Male | 178 | 75.00 | 89 |
| AB03 | 36 | Male | 176 | 83.00 | 93 |
| AB04 | 21 | Male | 180 | 81.64 | 88 |
| AB05 | 23 | Male | 195 | 78.02 | 98 |
| AB06 | 22 | Female | 168 | 72.42 | 87 |
| AB07 | 32 | Female | 178 | 73.93 | 91 |
| AB08 | 32 | Female | 173 | 74.56 | 89 |
| AB09 | 36 | Male | 175 | 70.00 | 91 |
| AB10 | 24 | Male | 196 | 77.00 | 103 |

#### b) Task Protocol

1. Each participant walked on the narrow beam without wearing the exoskeleton. Before starting the experiment, each participant needed to walk at least 75 % of the beam length in at least three trials (not necessarily consecutively) without falling off of the beam. This ensures that all participants have a comparable baseline balance capability. All participants met this requirement.
2. Participants then donned the hip exoskeleton, which was commanded to a zero-assist/transparent mode. They performed six beam walking trials with the exoskeleton set to transparent mode. This phase familiarized participants with the dynamic behavior and inertia of the exoskeleton, allowing them to adapt to its presence.
3. Next, participants performed six additional trials under the active assist condition to familiarize themselves with the assistance and to individually tune the control parameters. The assistance torque, given by *λ*_gain_ *D*(*α*_T_) (Eq. 9), was personalized through the following process. The two gain levels tested, *λ* = 0.75 (15%) and *λ* = 1.0 (20%), were selected based on pilot studies in which participants consistently preferred one of these two intensities, motivating their use as the candidate levels for individualized tuning. Each participant experienced both levels in sequence within the same block of trials, allowing direct comparison. Gain selection was based on participants’ verbal feedback regarding perceived appropriateness of the assistance, specifically, whether the torque felt disruptive to their natural balance strategy or comfortable and appropriately supportive. The preferred gain level was then fixed for all six subsequent experimental sessions.
4. Following this tuning phase, participants completed six experimental sessions. Each session included six beam walking trials: three with active assist and three without assistance. The trial order was randomized to mitigate adaptation, learning effects, and order bias. Participants were not provided any information about the assistance condition.
5. Breaks were provided between sessions to provide rest to the participants and mitigate the effects of fatigue. At the end of each session, participants completed a questionnaire assessing the perceived helpfulness of the device and whether they could distinguish active assist from no assist trials.
6. To quantify the effect of the added mass of the exoskeleton on mediolateral stability, participants returned for an additional session to walk on the balance beam without wearing the exoskeleton (baseline condition), and we compared their performance to the exoskeleton no assist and with active assistance conditions. In the additional session, each participant walked on the balance beam 18 times.

### D. Data Collection and Evaluation

We measured torso and leg kinematics using three integrated inertial measurement unit (IMU) sensors (3DM-CV7-AHRS, MicroStrain by HBK, USA) placed on the left leg, right leg, and torso over top of the exoskeleton straps and vest. We placed these sensors during the trials with the exoskeleton, but they were not present during the trials without the exoskeleton. These sensors recorded segment angles and angular velocities in real time. Additionally, we recorded exoskeleton control signals, including hip torque commands and actual torque readings from embedded load cells, during each beam walking trial.

#### Human-Centric Evaluation

To evaluate the effect of exoskeleton assistance on mediolateral balance performance, we used custom MATLAB (MathWorks, Natwick, MA, USA) scripts to compute several metrics: the distance traveled by each participant on the beam, walking speed, and questionnaire ratings. We averaged each metric per condition and participant across the 18 trials.

##### Distance Traveled along the Beam

We measured the distance traveled on the beam before failure for each trial using a manual marking system. Failure was defined as the participant stepping off the beam, touching the ground with any part of their foot, or unfolding their arms. Upon failure, the experimenter marked the floor at the location of the heel of the leading foot at the moment of ground contact. To prevent visual anchoring or participant distraction, these locations were projected onto and recorded via a parallel reference beam located adjacent to the experimental setup, rather than marking the walking path itself. The distance was measured with a standard tape measure from the edge of the starting platform to the recorded failure point. To represent the cumulative distribution of successful walking distances across trials, we computed survival curves based on the number of trials each participant successfully reached a given distance along the beam. At the start of each condition (active assist or no assist), all 180 trials (10 subjects × 18 trials) were counted as surviving. As participants stepped off the beam at different distances, the number of surviving trials decreased, producing the group-level survival curves.

We also calculated the percentage of beam completed, which was defined as the total distance traveled across all trials under each condition (active assist, no assist, and unencumbered baseline) divided by the maximum possible walking distance. For this analysis, we only included the 4 cm width portion of the beam and removed the starting platform of each trial (i.e., 10.8 m subtracted in total), so that the maximum possible walking distance was 90 m (18 trials × 5 m = 90 m). The total distances traveled were then normalized to this maximum, yielding the percentage of the beam successfully traversed under each condition [36].

##### Walking Speed

Average walking speed during each trial was calculated as the total distance walked divided by the time on the beam.

##### Questionnaire

We collected responses from a questionnaire after each trial and computed the average score for each condition and participant. Participants rated how much the exoskeleton helped them stay balanced during the task on a Likert scale [37] from –3 to 3 (–3 = disturbing, 0 = no help, 3 = helping perfectly). In addition, to assess whether participants could distinguish between active assist and no assist conditions, we asked them to rate how well they could detect the exoskeleton moving their torso or leg (1 = could not tell at all; 5 = very easy to feel). This question served as a manipulation check to ensure participants were aware of the exoskeleton’s actuation.

#### Engineering Evaluation

The primary control objective of the developed controller was to regulate mediolateral balance by estimating excess *WBAM*_*foot*_ and applying corrective torque to counteract it. To assess the mechanical efficacy of the control law, we performed an engineering evaluation comparing the active assist and no assist conditions. We computed two metrics: normalized mediolateral CoM deviation and normalized *WBAM*_*foot*_ deviation.

##### Normalized mediolateral CoM Deviation

CoM deviation was estimated using a simplified biomechanical model that approximated whole body mediolateral CoM motion from the torso and leg angles using Eq. 3. We quantified CoM deviation as the absolute distance of the CoM with respect to the stance foot/center of the beam in the mediolateral plane. We integrated the mediolateral CoM deviation with respect to time and divided it by the beam walking distance to get the normalized mediolateral CoM deviation.

##### Normalized WBAM_foot_ Deviation

We estimated *WBAM*_*foot*_ about the stance foot from the angle, angular velocity, and inertia of each segment using Eq. 2. The absolute value of the deviation of the *WBAM*_*foot*_ from zero was integrated with respect to time for each trial. We divided *WBAM*_*foot*_ deviation by the beam distance traveled to get the normalized frontal-plane *WBAM*_*foot*_ deviation. For both ML CoM and WBAM, we calculated the cumulative absolute deviation. Starting from a calibrated zero-reference (neutral standing posture on the beam), the deviation was recorded at each sampling instant. We computed the cumulative sum of these absolute deviations across the entire duration of the trial:

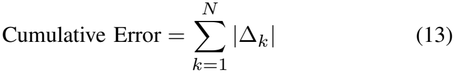

where Δ_*k*_ is the deviation at sample *k*, and *N* is the total number of samples recorded until the trial’s end. To account for the fact that participants traveled different distances before stepping off the beam, this cumulative error was normalized by the distance traveled. We selected distance traveled rather than time as the primary normalization metric for two reasons. First, distance is the direct, physical definition of task success in beam walking and is consistent with how prior beam-walking balance studies have quantified performance [7], [33], [38], yielding a bounded, interpretable percentage of a fixed physical target rather than an arbitrary time window. Second, a time-based metric would be confounded by each participant’s self-selected walking speed, as two participants with identical underlying balance capability but different cadences would accrue different times-to-failure even if they lost balance at the same location on the beam, making elapsed time a less direct index of balance performance than the distance actually covered before failure. Finally, the results were scaled by body height (for CoM) or body weight *×* body height *×* averaged walking speed (for *WBAM*_*foot*_) to get dimensionless metrics in order to compensate for anthropometric differences [39]–[41].

This approach provides a standardized measure of total destabilizing dynamics encountered per meter of the task, ensuring that the performance of a participant who traveled the full 5 m beam can be directly compared to one who stepped off earlier.

### E. Statistical Analysis

We evaluated the effect of exoskeleton condition (active assist and no assist) on each metric: distance traveled along the beam, walking speed, mediolateral CoM deviation, and *WBAM*_*foot*_ deviation. For each metric, one value per participant per condition was computed to satisfy the independence assumption. For each metric, we assessed the normality using the Shapiro-Wilk test [42]. If the normality assumption was satisfied, we used a paired *t*-test to assess the effect of exoskeleton condition on each metric. If normality was not satisfied, a Wilcoxon signed-rank test was used. The effect size was quantified using Cohen’s *d*_*z*_, defined as the mean of the paired differences divided by the standard deviation of the paired differences across participants [43].

For percent distance traveled along the beam, which involved three conditions (Active Assist, No Assist, and Baseline), we first fit a one-way repeated-measures ANOVA to assess the main effect of condition. Upon detecting a significant main effect, post-hoc pairwise comparisons were conducted with Tukey’s honestly significant difference correction for multiple comparisons. For all analyses, the significance threshold was set at *α* = 0.05.

## III. Results

### A. Human-Centric Outcomes

#### Balance Retention Along the Beam

At the beginning of the beam, where the surface was wider (8.4 cm over the first 0.6 m), survival rates were identical between the two conditions, with no step-offs observed (Fig. 3a). As the beam narrowed, the difference between conditions became more pronounced: active assist trials showed higher survival and fewer early step-offs, whereas the no assist condition declined more steeply, reflecting earlier losses of balance (Fig. 3a). This widening gap suggests that exoskeleton assistance provided continuous stabilizing support throughout beam traversal, reducing the likelihood of premature step-offs at any distance.

**Fig 3.**
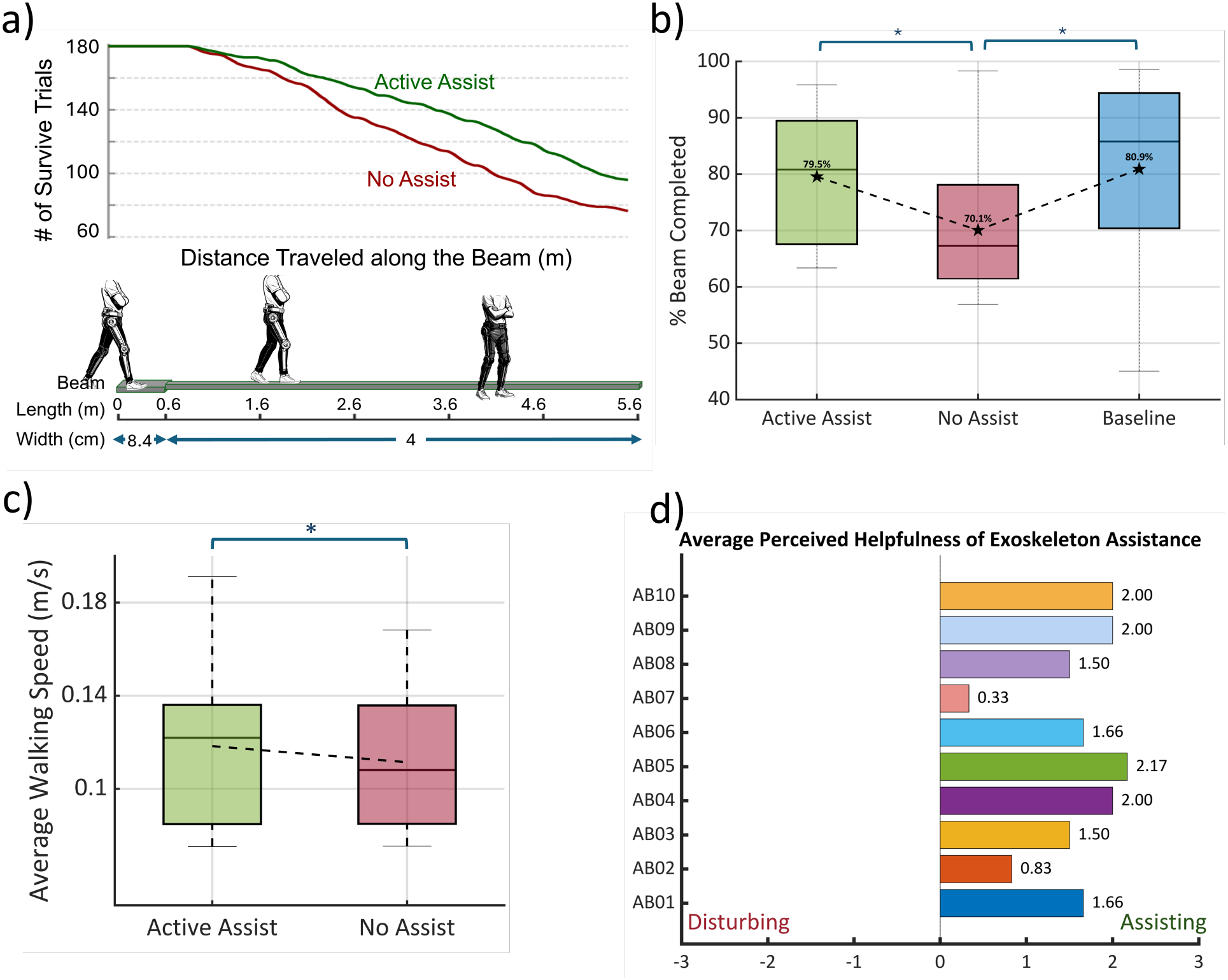
Group-level human-centric outcomes during beam walking under active assist and no assist conditions. (a) *Survival curves* indicating the number of successful trials remaining at each beam position. Each condition included 180 total trials (18 trials ***×*** 10 participants). (b) *Percentage of beam completed* across 18 walking trials per participant, summarized as group-level box plots. (c) *Average beam walking speed* across all trials, computed as the distance traversed divided by the trial duration, summarized as group-level box plots. (d) *Perceived helpfulness ratings* of the exoskeleton assistance, reported on a 7-point Likert scale (***−*3** = disruptive, **+3** = highly helpful). For box plots, green bars represent the active assist condition; red bars represent no assist. Dashed black lines show group averages. We used paired ***t***-tests to compare the percentage of beam completed and average walking speed between conditions. For all statistical analyses, the significance threshold was set at ***α* = 0.05** and * indicates a statistically significant difference.

#### Task Completion: Beam Walking Distance

Participants walked a significantly greater distance (across all trials, 8.5 meters further, averaged across 10 participants) under the active assist condition (mean: 79.5% of maximum) compared to no assist (mean: 70.1%; paired *t*-test, *p* = 0.049, Cohen’s *d*_*z*_ = 0.89, Fig. 3b, Table II). This corresponds to a mean improvement of 9.4 percentage points (95 % CI: 1.83-17.16) attributable to the active momentum-based control. Second, we evaluated these results against the unencumbered baseline (mean completion: 80.9%). The addition of the 6 kg exoskeleton in the no assist condition significantly degraded performance (paired *t*-test, *p* = 0.048, Cohen’s *d*_*z*_ = *−*0.89, Fig. 3b, Table II), confirming that added mass and altered inertia adversely impact stability. However, the implementation of active assistance successfully mitigated this “weight penalty.” There was no significant difference between the active assist condition and the unencumbered baseline (paired *t*-test, *p* = 0.965, Cohen’s *d*_*z*_ = *−*0.08, Fig. 3b, Table II). This indicates that the proposed control strategy successfully neutralized the destabilizing effects of the hardware’s mass, restoring the users’ performance to their natural baseline levels. Finally, correlation analysis revealed that the improvement in performance (Δ% between active assist and no assist) was not significantly associated with participant height (*ρ* = *−*0.243, *p* = 0.498) or weight (*ρ* = *−*0.139, *p* = 0.707). This suggests that by incorporating participant anthropometrics directly into the control law, the exoskeleton provides a robust stability benefit across diverse body types.

**TABLE 2.**
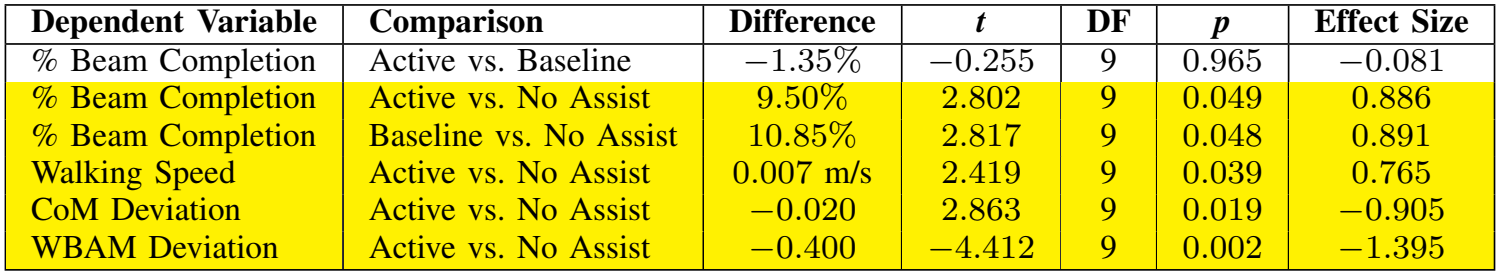
Statistics Summary (Paired ***t***-Tests for Walking Speed, CoM Deviation, and WBAM Deviation; Post-Hoc Paired ***t***-Tests With Tukey Correction for Percent Beam Completion). Significant Results Are Shaded.

| **Dependent Variable** | **Comparison** | **Difference** | ***t*** | **DF** | ***p*** | **Effect Size** |
|---|---|---|---|---|---|---|
| % Beam Completion | Active vs. Baseline | −1.35% | −0.255 | 9 | 0.965 | −0.081 |
| % Beam Completion | Active vs. No Assist | 9.50% | 2.802 | 9 | 0.049 | 0.886 |
| % Beam Completion | Baseline vs. No Assist | 10.85% | 2.817 | 9 | 0.048 | 0.891 |
| Walking Speed | Active vs. No Assist | 0.007 m/s | 2.419 | 9 | 0.039 | 0.765 |
| CoM Deviation | Active vs. No Assist | −0.020 | 2.863 | 9 | 0.019 | −0.905 |
| WBAM Deviation | Active vs. No Assist | −0.400 | −4.412 | 9 | 0.002 | −1.395 |

#### Walking Speed on the Beam

The comparison of walking speeds between conditions reached statistical significance (paired *t*-test, *p* = 0.0386, Cohen’s *d*_*z*_ = 0.76, Fig. 3c, Table II), with faster speeds observed in the active assist condition than in the no assist condition (Fig.3c). This increase in speed suggests that the momentum-based exoskeleton support reduced the need for frequent corrective adjustments, allowing participants to sustain a steadier forward progression.

#### Perception of Exoskeleton Helpfulness

All participants found the exoskeleton to be helpful, consistently reporting that the applied torques contributed positively to their balance control (mean perceived helpfulness score across subjects = 1.57 *±* 0.58, Fig. 3d). In addition, participants were asked whether they could detect when the exoskeleton was actively applying assistance to their torso or swing leg. All participants were able to clearly perceive when the exoskeleton was actively applying assistance to their torso or swing leg (mean detection rating across subjects = 4.2 *±* 0.8 on a 1–5 scale), confirming that the reported helpfulness reflects a valid and detectable intervention. These subjective ratings align with the balance improvements observed, reinforcing the validity and perceived effectiveness of the proposed momentum-based controller.

### B. Engineering Evaluation of Momentum-Based Control

The results showed that the CoM deviation was significantly reduced in the active assist condition (paired *t*-test, *p* = 0.019, Cohen’s *d*_*z*_ = *−*0.90, Table II; Fig. 4c, top). The representative traces (Fig. 4b, top) illustrate this effect: compared to the no assist condition, where CoM deviation frequently reached large excursions, the active assist condition exhibited smaller and more tightly bounded oscillations around the beam centerline. The group-level variability across participants was smaller compared to the no assist condition, suggesting more consistent stabilization benefits. These results indicate that exoskeleton assistance effectively constrained lateral excursions of the mediolateral CoM and prevented it from deviating too far from the base of support, helping users maintain a straighter trajectory along the beam.

**Fig 4.**
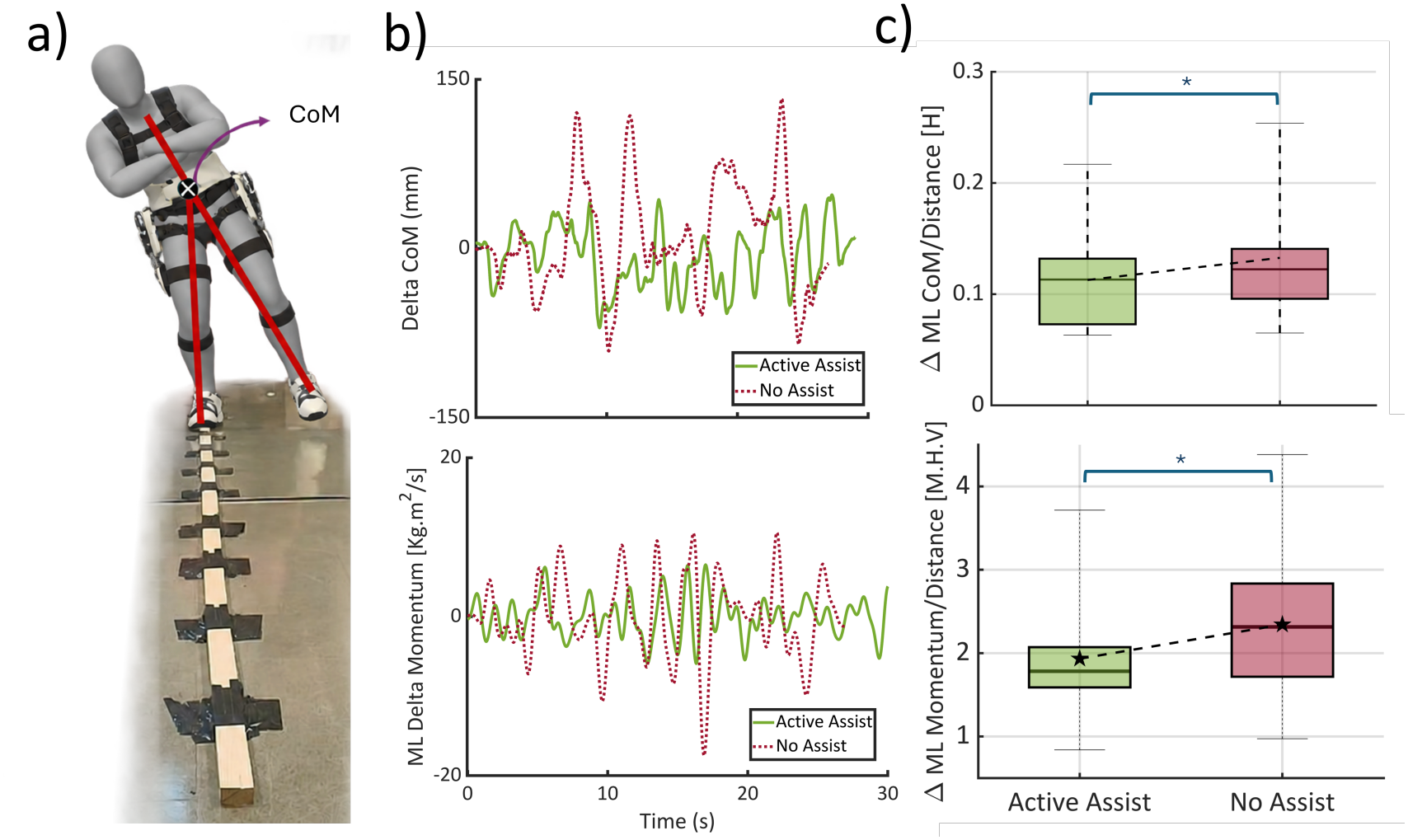
Engineering evaluation of momentum-based control. (a) Representative participant performing the beam walking task. (b) Example trial traces of mediolateral center of mass (CoM) deviation (top) and frontal-plane whole-body angular momentum about foot (***WBAM***_***foot***_) deviation (bottom), shown relative to the neutral stationary position at the start of the beam. With exoskeleton assistance, deviations in both CoM and ***WBAM***_***foot***_ are reduced. (c) Group-level results (***N* = 10**): normalized mediolateral CoM deviation (top), computed as the integral of absolute CoM displacement divided by walking distance and normalized to body height. Normalized frontal-plane ***WBAM***_***foot***_ deviation (bottom), integrated over time and divided by distance traveled and body mass, body height, and averaged walking velocity. Green bars represent the active assist condition; red bars represent no assist. Dashed black lines indicate group averages. We used paired ***t***-tests to compare the normalized mediolateral CoM deviation and the normalized frontal-plane ***WBAM***_***foot***_ deviation between conditions. * denotes statistical significance at ***p <* 0.05**. To comply with bioRxiv policies, we anonymized the participant in the photo using generative artificial intelligence.

Similarly, *WBAM*_*foot*_ deviation was significantly reduced with assistance (paired *t*-test, *p* = 00169, Cohen’s *d*_*z*_ = *−*1.395, Table II; Fig. 4c, bottom). The representative trial shown in Fig. 4b, bottom) highlights how the no assist condition produced repeated bursts of large angular momentum deviations, whereas active assist dampened these fluctuations and kept *WBAM*_*foot*_ closer to zero. The group of participants demonstrated clear reductions in normalized *WBAM*_*foot*_ under the active assist condition, indicating that the controller consistently dampened destabilizing angular momentum. Variability across participants was comparable between conditions, though the median *WBAM*_*foot*_ deviation was lower under assistance. This outcome supports the controller’s intended mechanism of action: by applying partial corrective torques, it successfully prevented the accumulation of destabilizing angular momentum during beam walking.

Taken together, the reductions in both mediolateral CoM and frontal-plane *WBAM*_*foot*_ deviations confirm that the controller achieved its intended function of moderating destabilizing dynamics.

## VI. Discussion

Despite rapid progress in wearable robotic exoskeletons, most devices have been designed under the implicit assumption that balance is already well coordinated by the human user or bypassed by the use of a walker or crutches [16], [44], [45]. As a result, current devices focus mainly on sagittal plane assistance to reduce effort by optimizing propulsion, reducing metabolic cost, or restoring joint kinematics [8], [46], while leaving mediolateral stability largely unaddressed [47]. Yet, bipedal locomotion requires active motor control to maintain walking stability, especially in the mediolateral direction [4]. In fact, dynamic stability is essential for bipedal walking. Without it, humans cannot sustain gait [48], [49]. However, assisting mediolateral balance remains one of the most critical yet under supported applications for robotic exoskeletons, especially in challenging environments where foot placement is constrained [2]. In this study, we presented an mediolateral-powered hip exoskeleton to assist balance control of able-bodied individuals when walking on a narrow beam. The exoskeleton assistance enabled the participants to walk on the beam longer and faster compared to the no assist condition and was perceived to be helpful in facilitating the beam walking task. We observed an average of 9.4 % improvement in beam-walking performance (equivalent to a 47 cm farther distance in each trial), which may be associated with reduced fall risk, since beam-walking performance has previously been used as a predictor of fall risk. A previous longitudinal study of walking on similar narrow beams (three beams of 4, 8, and 12 cm widths with total length of 12 m) showed that an 8.3 % improvement in beam-walking performance corresponded to approximately a 32 % decrease in 12-month odds of falling [35]. While it does not by itself demonstrate that our intervention reduces real-world falls, which is beyond the scope of the present study, this correlation establishes beam-walking distance as a validated, meaningful assessment of balance function. Hence, our study provides the first, direct evidence that wearable robotic systems can assist mediolateral balance through frontal-plane assistive torque applied at the hips, ushering in a new era where exoskeletons not only augment gait robustness, but also actively stabilize it.

Our exoskeleton design concept is motivated simply by known human neuromechanics of dynamic balance control and physics. Biomechanists often model and evaluate human balance in walking via an inverted pendulum system [50]. Based on the model, the goal of balance control is to maintain body’s CoM within a controllable range relative to the base of support, thereby preventing falls. In addition, research in neural control of balance and biomechanics has identified that humans use hip joints mainly to maintain mediolateral balance when walking in constrained environments, including narrow beam [7]. Under this strategy, the goal of hip abduction and adduction is to rotate body segments (such as the torso and two lower limbs) to counteract the deviation of angular momentum and restore whole-body balance. These prior physical models and knowledge about human balance control inspired us to formulate exoskeleton control for assisting mediolateral balance as an inverted pendulum control problem, monitor the CoM and *WBAM*_*foot*_, and use feedback control to stabilize the *WBAM*_*foot*_. Due to the compliance from our low-level exoskeleton control (i.e., admittance control), the exoskeleton dampen the excessive trunk sway that protected the deviation of CoM in the mediolateral direction from the beam line without intervening in the natural human motor control strategy.

To ensure the assistive strategy was broadly applicable, the control law incorporated each participant’s height and weight to scale the assistive torque relative to their specific *WBAM*_*foot*_. Statistical analysis confirmed the success of this individualized approach; performance improvements were not significantly correlated with height (*ρ* = *−*0.243, *p* = 0.498) or weight (*ρ* = *−*0.139, *p* = 0.707). This demonstrates that by using a physics-based model tailored to the user’s anthropometrics, the exoskeleton provides a consistent stabilizing effect regardless of body size.

In summary, because of the prior elegant theories and mechanisms in understanding and modeling human balance control, we were able to build a simple yet effective exoskeleton control for augmenting gait robustness without the need for any data-driven approaches, which require prior data collection and labeling, and often provide limited insight and transparency into the underlying control decision-making. Our hip exoskeleton can be extended and applied to other real-world challenges beyond walking on a narrow beam. Previous studies have identified several primary strategies for human dynamic balance control in daily environments, including rotating body segments to counteract the deviation of whole body angular momentum, shifting the center of pressure (CoP) under the feet, and adjusting the placement of the swing foot to modify the base of support [2], [7]. In this study, the exoskeleton and its control addressed the first listed strategy. The control of bilateral hip abduction/adduction exoskeleton counteracts excess *WBAM* about a pivot point at the stance foot and adaptively dampen any increases in the user’s sway and momentum. Since our hip exoskeleton directly assists a fundamental balance control strategy of human walking, it should be useful for other real-world scenarios. First, our design should be especially beneficial when the other strategies are limited, such as limited foot placement options or compromised ankle control. For example, navigating soft terrain, such as sand, requires enhanced mediolateral pelvic control and precise regulation of momentum due to unstable ground conditions for CoP adjustment [51]. When walking on crowded sidewalks, navigating through narrow pathways in construction zones, or stepping onto curbs, the foot placement option becomes limited, and angular momentum regulation is the dominant strategy for maintaining balance [52]. In these realistic situations, our exoskeleton assistance is well-suited to supporting walking stability. Second, our exoskeleton control can be further expanded to incorporate other strategies to assist dynamic balance control. For example, hip control also plays critical role for foot placement during swing [2], [53]. Studies have shown that a hip exoskeleton can modulate foot placement to modify step width [20], [23]. There is an opportunity to advance our hip exoskeleton control to assist both the *WBAM*_*foot*_ regulation strategy and the foot placement strategy for enhanced dynamic walking stability. Further control advancements and evaluation of our hip exoskeleton in daily environments for balance enhancement will be our future work.

Moreover, our exoskeleton that assists mediolateral balance could benefit populations with weak or diminishing hip strength or balance control, such as people with lower limb loss [34] or older adults [54]. For example, individuals with lower-limb amputations often have hip weakness and impaired sensorimotor control [34], limiting their ability to use the balance control strategies that involve hip joints to maintain balance. Our mediolateral-powered hip exoskeleton may be used as an assistive device to enhance their walking stability in daily activities and, therefore, increase their participation in community living and quality of life. The device may be also used as a therapeutic device, which can assist or challenge the patients gait stability, in clinical therapies. In future studies, we plan to test our controller in larger and more diverse populations and tailor our device control for different populations and clinical use.

The performed baseline test served as a reference understand the impact of the exoskeleton on their dynamic walking stability. On average, the participants completed 80.9 % of the total distance on the beam walking task without wearing the exoskeleton (Fig. 3b). When the exoskeleton was worn without active assistance, because of the added weight and inertia, the participants’ ability to walk on the narrow beam stably was significantly reduced compared to baseline, which was consistent with the knowledge that weight bearing negatively affects balance and gait mechanics [55]–[58]. However, when the exoskeleton assistance was active, the performance returned to baseline level. This additional comparison further confirmed the effectiveness of our exoskeleton control in assisting the dynamic balance control. This approach of balance control could aid people with progressive neurodegenerative disorders who might not have the ability to benefit from neurorehabilitation. Nevertheless, the exoskeleton assistance did not yield better performance than baseline, possibly because (1) the recruited participants are able-bodied young individuals who produced high baseline performance, and (2) the added weight and inertia is high enough that they counterbalanced the benefit of exoskeleton assistance on walking stability. A similar observation has also been reported in a recent study which showed that the added weight balanced the benefit of exoskeleton assistance for energetic benefit [14]. We acknowledge that the current system achieves a “break-even” point rather than an absolute improvement over the unencumbered baseline. This highlights a persistent challenge in wearable robotics: the metabolic and stability cost of the hardware’s mass. However, the ability of our momentum-based controller to neutralize a 6 kg load is relevant and impactful. It should also be noted that one of the participants performed better than their baseline with the help of active assistance (Fig. S1, Supplementary Material), which shows that this approach has the potential to improve performance beyond the baseline. For users with existing balance deficits, the active torque assistance provided by the device may overcome internal physiological limitations that affect their performance even during baseline. Therefore, our results highlight the need to further improve exoskeleton hardware and actuator design to reduce the weight of the exoskeleton to enhance the benefit of wearable devices for balance and movement augmentation.

We also considered whether the reduced no-assist performance could partly reflect mechanical coupling introduced by the hip orthosis itself, rather than added mass and inertia alone. We expect any such coupling to be small by design for the following reasons: In the sagittal plane, the pelvis-torso connection is a frictionless hinge joint, so sagittal-plane motion remains effectively transparent. In the frontal plane, the actuators were actively controlled to emulate a transparent mode in the no-assist condition, compensating for the device’s intrinsic impedance rather than imposing it. We therefore continue to attribute the reduced no-assist performance primarily to the added mass and inertia of the device, though we cannot fully rule out a smaller contribution from residual pelvis-torso coupling.

Our study has additional limitations that need to be investigated in the future. First, our study examined the short-term effects of using the hip exoskeleton on balance. Over time, users can adapt the way that they utilize the exoskeleton warranting investigation on the long-term effects of using the device. It would be interesting future research to understand the physical and cognitive adaption of the exoskeleton users in balance control and balance confidence. In addition, as the very first attempt, the study recruited able-bodied individuals only. We noticed that choosing the right task difficulty level is critical to show the benefit of the exoskeleton for the testing population. If the beam balance task is too easy or challenging for a participant, the ability to assess the effects of the exoskeleton are limited. Hence, for future studies of patient populations, task difficulty must be carefully adjusted, e.g., by widening or narrowing the beam, to ensure feasibility and to better capture the benefits of exoskeleton assistance.

## V. Conclusion

In conclusion, this work demonstrated that a mediolateral powered hip exoskeleton and a momentum-based controller can actively assist mediolateral balance during a beam walking task. The design of the exoskeleton and its control is inspired completely by physics and the neuromechanics of humans in dynamic balance control. By directly regulating whole-body angular momentum through bilateral, coordinated hip abduction and adduction assistive torque, the exoskeleton assistance yielded less center-of-mass sway and enabled participants to walk significantly farther and faster on the narrow beam. In addition, the assistance was perceived as helpful by users, showing the potential of our hip exoskeleton to improve dynamic walking stability. These results provide the first direct evidence that wearable exoskeleton systems, powered mediolaterally at bilateral hips, can assist balance and walking stability, offering a promising new direction for exoskeletons that goes beyond helping sagittal plane motion and walking energetic efficiency. Future studies should evaluate long-term use, optimize assistance for impaired populations such as lower-limb amputees and older adults, to evaluate robustness and usability in everyday environments.

## Acknowledgment

The authors thank William Brooks and Xavier Caceres for their assistance with the experimental protocol, and Dr. Abbas Alili for his guidance on the experimental setup, hardware implementation, and system integration.

## Author contributions

A.N. and V.N. contributed to the conceptualization, data acquisition, analysis, interpretation, and writing of this work. J.R.T. contributed to the conceptualization, analysis, interpretation, and writing of this work. H.H. contributed to the conceptualization, analysis, interpretation, and writing of this work. *Competing interests:* The authors declare no competing interests.

## Data and materials availability

All data and code needed to evaluate the conclusions in the paper are present in the paper, the Supplementary Materials or the Dyrad repository (DOI: 10.5061/dryad.zcrjdfntb).

## SUPPLEMENTARY MATERIAL

### S1 INDIVIDUAL VARIABILITY IN BEAM WALKING PERFORMANCE

While group-level analysis (Fig. 3) demonstrates that active assistance restores balance performance to unencumbered levels, the small sample size (*N* = 10) necessitates a more granular look at individual responses to the controller. We provide a detailed slope graph (Fig. S1) to illustrate how each participant’s ability to navigate the narrow beam was affected by the exoskeleton’s mass and the subsequent active torque assistance.

First, we observed that the Baseline performance (unencumbered walking) varied significantly across participants, ranging from 45.02% to 98.6% completion. This confirms that the 4 cm narrow beam task is sufficiently challenging to reveal innate differences in postural control, even among healthy, able-bodied young adults.

Second, the individual trends reveal a near-universal performance drop in the No Assist condition compared to Baseline. For 9 out of 10 participants, wearing the 6 kg exoskeleton without active control reduced the distance traveled on the beam (average decrease of 10.8 percentage points). This “cost of transport” for balance highlights the destabilizing effect of added mass and altered inertia on narrow bases of support [56], [59].

Third, the Active Assist condition effectively reversed this trend for nearly all participants. Specifically, we observed that: 1) 3 out of 10 participants showed an immediate improvement in performance when the active assistance was engaged compared to the No Assist condition. 2) Participant AB06 reached 95.75% completion with Active Assist, performing better than their original unencumbered Baseline (87.33%). 3) 6 out of 10 participants saw their performance successfully restored to levels comparable to their unencumbered Baseline, effectively neutralizing the 6 kg load of the device.

These individual data points underscore the consistency of the momentum-based control law. By scaling the corrective torques to each user’s specific anthropometrics (height and weight), the exoskeleton provides a stabilizing “break-even” effect that is robust to the wide range of innate balance capabilities found in the cohort.

### S2. EXOSKELETON CONTROL MECHANISM DURING BEAM WALKING

This section explains the functioning of the momentum-based hip exoskeleton controller in detail. The control strategy is grounded in the biomechanics of mediolateral balance and relies on real-time sensing of torso and leg dynamics. We measured torso sway angle (top panel of Fig. S2) to: (i) indicate the lateral direction of imbalance and (ii) identify which leg is in stance and which is in swing. A positive torso angle corresponds to the right leg being the stance leg and the left leg the swing leg, while a negative angle indicates the opposite. This sway represents the natural counterbalancing action of the torso against the swing leg. We measured torso momentum (red trace) from an inertial measurement unit and compared it to the analytically derived desired momentum (green trace) obtained from the inverted pendulum model (middle panel of Fig. S2). The difference between these two values quantifies the excess momentum, which the controller seeks to counteract. This residual is translated into a corrective torque command. Through pilot subject testing, we determined that applying approximately *λ*_*gain*_ by 20 % of this corrective torque to the stance leg actuator, and about *λ*_*gain*_ by 5 % to the swing leg actuator, yields the most effective stabilizing action. The allocation is dynamically adjusted based on torso sway direction to ensure the corrective torque is properly distributed between the legs. The partial corrective torque from the exoskeleton (bottom panel of Fig. S2) acts to reduce excess mediolateral momentum, effectively “harvesting” the imbalance and redistributing it across the stance and swing legs. Notably, the controller’s corrective response is slightly delayed due to the low-pass filter implemented to smooth the inherently jerky nature of raw momentum signals. This filtering reduces mechanical stress on the actuators and prevents discomfort to the wearer, while still delivering stabilizing support. Overall, this control pipeline demonstrates how wearable sensing, simple biomechanical modeling, and momentum-informed actuation can be integrated into a real-time stabilizing strategy for narrow-beam walking.

**Fig S1.**
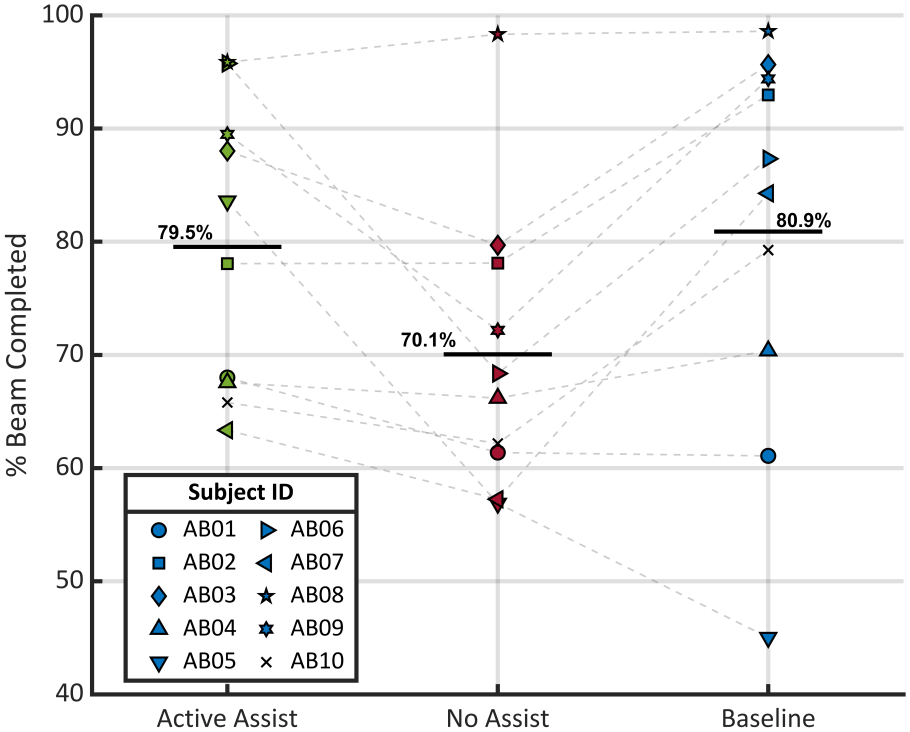
Individual subject performance across experimental conditions (slope graph). Each marker represents a single participant (***N* = 10**). Dashed lines connect individual performance across the Active Assist, No Assist, and Baseline conditions. Horizontal black lines indicate the group means for each condition. Despite varying baseline capabilities, the drop in performance due to exoskeleton mass (No Assist) and the subsequent recovery with Active Assist were consistent across the majority of the cohort.

**Fig S2.**
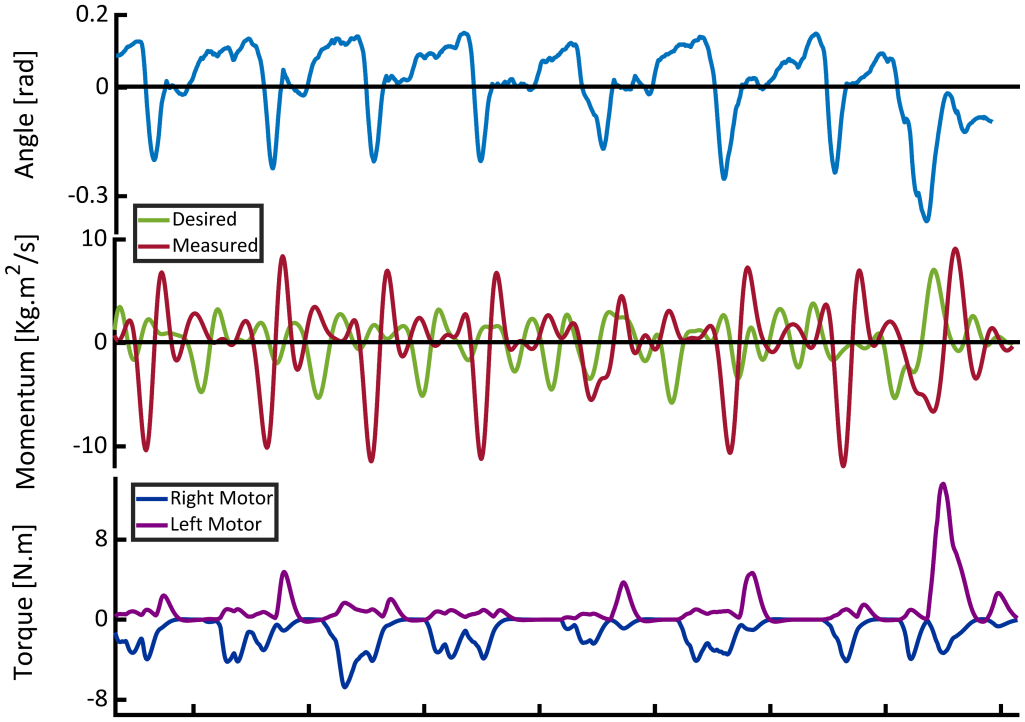
Representative example of momentum-based hip exoskeleton control during beam walking. Top: Torso sway angle, used to determine stance versus swing leg and imbalance direction. Middle: Torso angular momentum, with desired (green) from the inverted pendulum model and measured (red) from the three-segment model. Their difference quantifies excess momentum to be corrected. Bottom: Corrective torques applied at the left (purple) and right (blue) hip actuators. Occasional delays in actuator torque arise due to filtering, which smooths the raw momentum signal and prevents abrupt corrections.

**Fig S3.**
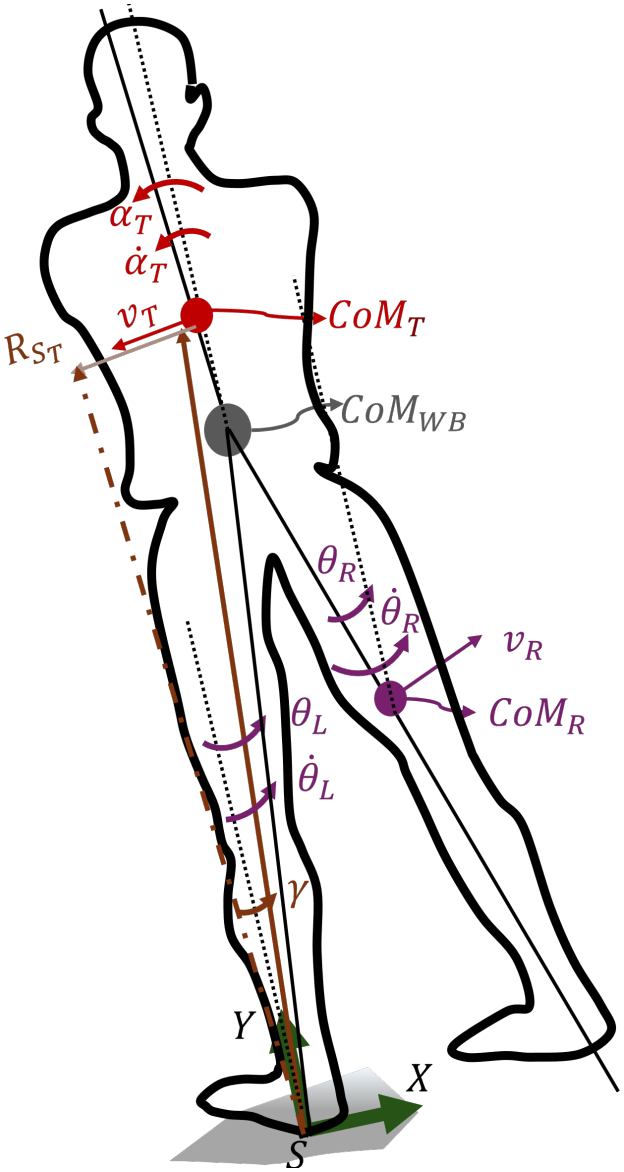
Three-link segmental model in the frontal plane. The model consists of the torso (***T***), stance leg (***L***), and swing leg (***R***). ***S*** denotes the stance foot contact point (pivot), which serves as the origin of the global coordinate system. Dashed vertical lines represent the gravity vector, from which all global segment orientations (***α***_***T***_, ***θ***_***L***_, ***θ***_***R***_) are measured. ***CoM***_***W B***_ represents the calculated whole-body center of mass, while ***CoM***_***s***_ and ***v***_***s***_ denote segment-specific centers of mass and velocities. Lever arms ***R***_***Ss***_ represent the distance from the pivot ***S*** to each segment’s CoM, forming the basis for the angular momentum calculations in (2).

### S3. KINEMATIC MODELING AND MOMENTUM DERIVATION

This section provides the detailed geometric and physical derivation of the whole-body angular momentum about the stance foot (*WBAM*_*foot*_) and center of mass (CoM) equations discussed in Section II. Fig. S3 illustrates the three-link model parameters scaled to the individual participant (Table I).

### A. Anthropometric Scaling

We estimate segment properties based on the Clauser dataset [26] scaled to each participant’s mass (*M*) and height. Let *L*_*leg*_ be the measured leg length and *L*_*T*_ be the torso length. For each segment *s*, the distance from its proximal joint to its center of mass 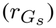 is defined as:

- Legs: 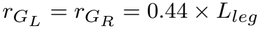 (from the hip).
- Torso: 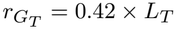 (from the hip).

### B. CoM Deviation (ΔCoM)

Because the beam width (4 cm) is extremely narrow, the control objective is to minimize the lateral CoM deviation from the beam’s center line. Using the global angles (*α*_*T*_, *θ*_*L*_, *θ*_*R*_) where 0^*°*^ represents a vertical neutral posture, the horizontal displacement of each segment’s CoM relative to its pivot is calculated as:

- 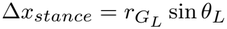 (relative to the foot).
- 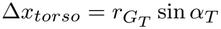 (relative to the hip).
- 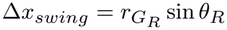 (relative to the hip).

The whole-body horizontal displacement (ΔCoM) is the mass-weighted sum of these lateral projections:

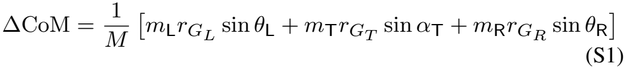

This “template” model treats the lateral mass redistribution of the torso and swing leg as relative shifts from the central hip axis, allowing for high-frequency real-time stability control.

### C. Detailed Derivation of Torso Angular Momentum

The control law relies on regulating the torso’s contribution to the total angular momentum about the stance foot contact point (*S*). In our momentum-based architecture, *H*_T_ is defined by both the rotation of the torso about its own center of mass and its orbital motion relative to the pivot *S*.

#### General Formulation

The angular momentum of the torso segment about the foot pivot *S* is given by:

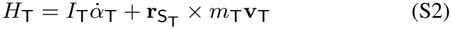

where *I*_T_ is the planar moment of inertia, 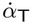 is the global angular velocity, 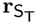 is the position vector from the foot to the torso CoM, and **v**_T_ is the linear velocity of the torso CoM.

#### Geometric Lever Arm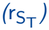

The instantaneous moment arm 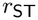represents the horizontal distance from the stance foot *S* to the torso CoM. This is derived from the triangle formed by the stance leg (*l*_*leg*_) and the torso segment 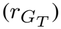. The straight-line distance *d* between *S* and the torso CoM is found via the law of cosines:

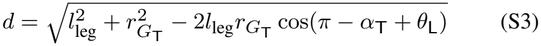

To obtain the lateral moment arm, we project this distance using the auxiliary angle *γ*, which represents the internal angle at the pivot *S* within the leg-torso triangle. Under the task-specific constraint where the stance leg is nearly vertical (*θ*_*L*_ *≈* 0), the orientation of this lever arm simplifies to *α*_T_ *− γ*. This trigonometric expansion ensures that the momentum calculation accurately reflects the torso’s contribution to the gravitational tipping moment about the narrow beam. Thus,

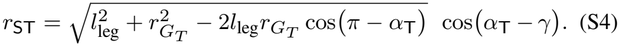

#### Simplification for Real-Time Control

In the 2D frontal plane, the cross product 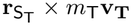 simplifies to 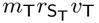, where **v**_T_ is the component of the CoM velocity perpendicular to the lever arm 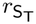. For the dominant torso sway motion, this is approximated as 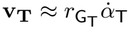. Substituting this into (S2) yields the computationally efficient form used in our control law:

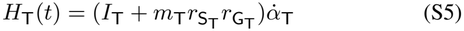

This formulation allows the controller to update the torso’s momentum contribution at high frequency (1000 Hz) by combining the fixed anthropometric constants with the instantaneous geometric lever arm 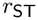 and IMU-derived angular rates.

